# Protein pull-down from nuclear extracts yields functional cohesin and CTCF for single-molecule experiments

**DOI:** 10.64898/2026.12.03.771019

**Authors:** Bartosz Maliński, Colleen C. Caldwell, Polina Selkova, Giuseppe Cortone, Francesca M. Pisani, Marco Simonetta, Gijs J. L. Wuite

## Abstract

Single-molecule techniques like correlative optical tweezers fluorescence microscopy provide detailed insights into protein-DNA interactions but often rely on purified proteins, which require extensive time-consuming optimization. Protocols based on preparations from nuclear extracts offer rapid access to fluorescent proteins, but a potential drawback derives from the presence in these samples of unlabelled “dark” proteins that complicate data interpretation. Here, we introduce a pull-down workflow from nuclear extracts to isolate fluorescently labelled human cohesin and CTCF proteins, minimizing the presence of “dark” proteins. Using an optical tweezers fluorescence microscope setup, we demonstrate that cohesin and CTCF from pull-down samples exhibit diffusive behaviour and different DNA residence times compared to the same proteins derived from nuclear extracts, which have been found to remain mainly static. “Dark” proteins present in nuclear extracts alter dynamics and DNA binding properties of the proteins of interest, affecting experimental outcomes. Our method bridges the gap between purified proteins and nuclear extracts, providing a fast and controlled approach to obtain functional proteins for single-molecule studies, enhancing the physiological relevance and interpretability of single molecule experiments based on optical tweezer fluorescence microscopy.

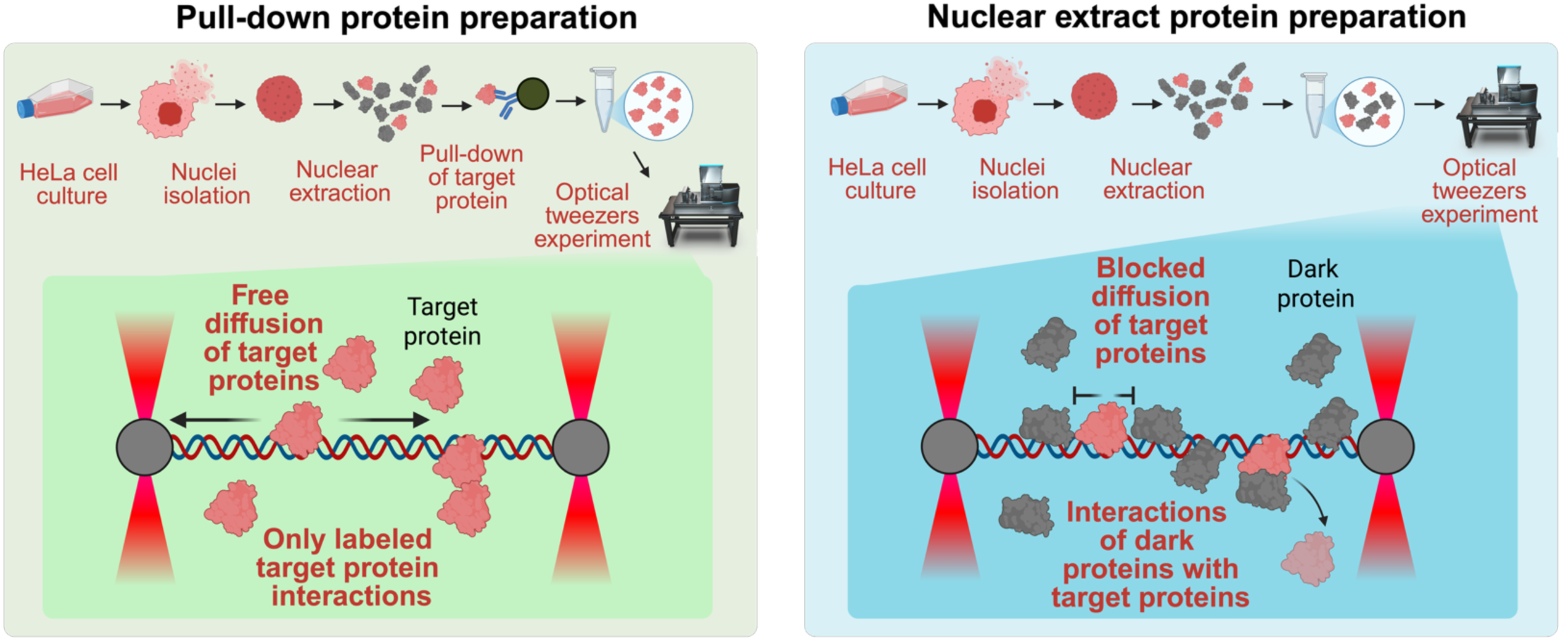
GRAPHICAL ABSTRACT.

## INTRODUCTION

Single-molecule methods have enabled researchers to directly visualize the behaviour and action mechanisms of individual DNA-binding proteins and DNA enzymes. By measuring protein properties such as diffusion rate, binding affinity or binding time on DNA, these techniques provide insights into dynamic heterogeneity, transient interactions and rare events that are often missed in bulk measurements (1–6). Among these single-molecule approaches, optical tweezers combined with fluorescence microscopy is widely used to study protein-DNA interactions (5–7). This platform allows for the manipulation of biomolecules and precise measurement of applied forces, while simultaneously visualizing protein dynamics with high spatial and temporal resolution (5,7). Consequently, it has been successfully applied to a range of biological contexts, including studies of DNA repair, replication, and chromatin organization (5, 8–11).

Purified proteins or nuclear extracts are mostly used for optical-tweezer experiments (1, 3, 12, 13). Both methods have specific drawbacks and benefits. Protein purification from non-mammalian cells such as bacterial or insect cell systems ensures a controlled experimental environment in which the components and their concentrations are precisely defined (14). However, in many cases, standard protein purification can be technically challenging, where optimization process can take months and may result in loss of activity or aggregation of the protein of interest (15–17). In addition, purified proteins lack interacting partners that may be essential for understanding their native role, unless they are co-expressed and purified together. When studying human proteins, expression in non-mammalian systems such as *E. coli* also results in proteins that lack crucial post-translational modifications (18).

To address these challenges, an alternative approach has been developed in which nuclear extracts (NE) from cells overexpressing fluorescently tagged proteins are directly used for single-molecule experiments (12, 13, 19). Compared to experiments using purified proteins, where regulatory co-factors are absent, use of NE experiments is thought to better replicate the cellular environment (12, 13, 19). However, the NE may still not fully represent the native cellular environment if prepared from heterogenous cell populations. This results in a mixture of proteins derived from cells in different cell cycle stages, creating a condition far from physiological and making it difficult to study cell stage specific protein behaviour, unless the population is synchronized beforehand (12, 20, 21).

The presence of unlabelled proteins in NE can also pose challenges. While these “dark” proteins can play important regulatory functions in the cell, *in vitro* they may influence the behaviour of the proteins of interest in ways that are difficult to control or detect, complicating interpretability of results. During nuclear extraction, proteins can also aggregate, especially in the presence of chromatin carry-over in samples, leading to formation of large complexes of multiple proteins and DNA, that can then interfere with target protein, changing its activity in a non-physiological manner (12, 13, 19). The presence of “dark” proteins is reported to be minimized by over-expressing the protein of interest, which should improve the ratio of protein of interest to nuclear proteins (12, 19).

To provide solutions to these challenges, we propose a protein pull-down (PD) workflow that combines the controlled conditions of experiments with purified proteins and the more physiological context provided by NE. Specifically, by combining method of NE, followed by anti-FLAG PD we have been able to isolate the human cohesin complex and CCCTC binding factor (CTCF) protein to validate our new workflow (12, 22, 23). While pull-down approaches are often used as a form of protein purification, here we apply it as a selective enrichment step for target protein rather than a tool to achieve high-purity protein batches. This allows us to retain aspects of the native protein environment, like post-translational modifications and correct complex assembly, while removing unlabelled background. Throughout this work, we use “pull-down” or “PD” to describe this approach, and “purification” to refer to more standardized, often chromatography-based methods aimed at obtaining high-purity protein batches. Note that the pull-down approach from NE has been used before to get fluorescent proteins for single molecule experiments, but not for optical tweezers (23).

Cohesin is a protein complex made of 4 core proteins: SMC1, SMC3, RAD21 and STAG1 or STAG2. It has been shown to participate in DNA damage and repair pathways (25, 26), ensuring chromosomal cohesion (27, 28) and gene regulation (29, 30, 31). CTCF is a zinc-finger protein that is crucial for genome organization and gene regulation. It has been shown to interact with cohesin (31, 32, 37). Cohesin associated to NIPBL has been reported to diffuse on DNA and extrude chromatin loops in an ATP dependent manner (23, 33, 34). Loop extrusion is halted when cohesin meets CTCF, which is often bound to CTCF binding site (CBS). This interaction results in generation of the topologically associating domains (TADs). Even though these proteins have been studied thoroughly, there are still unknowns regarding the behaviour of cohesin and CTCF (9, 31, 32, 37). This system, due to the dynamic behaviour of these proteins, provides a good research model to establish and test our workflow which would preserve the native state of PD protein complexes and their binding properties.

In this work we show that DNA binding dynamics and data output depend on the protein preparation method, where NE samples contain “dark” proteins that can influence the behaviour of the proteins of interest, which cannot be observed nor measured, potentially influencing interpretation of protein mediated mechanisms. While NE components may include biologically relevant interaction partners, they may also consist of non-specific or “sticky” background proteins. This can make it difficult to interpret data and establish whether observed effect reflects biological interactions or experimental artifacts (35). Use of both PD and NE samples enables direct evaluation of the effects of “dark” proteins on the protein of interest. With our workflow using CRISPR/Cas9 engineered cell lines with endogenous expression where we isolate the tagged protein of interest from NE environment, we also eliminate the need for high overexpression of target proteins limiting thus time spent on optimization of expression. Our pull-down workflow provides a solution to bridge the gap left by standard purification and nuclear extract approaches. It produces proteins that are functional in optical-tweezer experiments and reduces the presence of “dark” proteins, providing more controlled conditions for studying protein behaviour.

## MATERIAL AND METHODS

### Cell culture

HeLa WT cells (ATCC, #CCL-2) were cultured as monolayers in Dulbecco’s Modified Eagle Medium (DMEM; Capricorn) supplemented with 10% fetal bovine serum (FBS; Capricorn) and penicillin–streptomycin (Capricorn) at 37 °C and 5% CO₂.

HeLa RAD21-HALO-FLAG cells (gift from Dr. Jan-Michael Peters; previously used in 9, 23) were cultured in suspension culture in a 2:1 mixture of Spinner modification of Minimum Essential Medium Eagle (S-MEM; Merck) and MEM (Capricorn) supplemented with 5% FBS, penicillin–streptomycin, and glutamine (Capricorn) at 37 °C and 5% CO₂.

For transient overexpression of proteins of interest tagged by HALO and FLAG-Tag, CTCF cDNA was inserted to pcDNA 3.1 backbone (GenScript) downstream of CMV promoter and upstream of cDNA for HALO and FLAG tag. These custom plasmids were designed in-house and synthesized by GenScript (Piscataway, USA). Transfection of HeLa WT cells was performed using Lipofectamine 3000 (ThermoFisher Scientific) according to the manufacturer’s instructions. After lipofection, cells were cultured for 48h before protein extraction.

### Standard protein purification

Recombinant human cohesin (SMC1/SMC3-Flag/SCC1-TEV-HALO/His_10_-STAG1) and Flag-HALO-NIPBL-His_10_/MAU2 complexes were produced in Sf9 (ATCC, #CRL-1711) insect cells, as previously described (23), with minor modifications. The cell pellet of around 20 ml derived from a culture of insect cells infected with the relevant recombinant multi-gene baculovirus was resuspended in Lysis Buffer (50 mM Na₃PO₄ pH 7.5, 500 mM NaCl, 5% glycerol, 0.1% Tween 20) containing 1 mM phenylmethylsulfonyl fluoride (PMSF), 1 mM Benzamidine 30 μg/mL Leupeptin, 30 μg/mL Pepstatin, 30 μg/mL Chymostatin, 30 μg/mL Aprotinin, protease inhibitor cocktail (EDTA-free c0mplete™, Roche). The cell suspension was subjected to Dounce homogenization and centrifugation for 45 min at 46810 *g* at 4°C. The supernatant was combined with 5ml of Toyopearl AF-chelate-650M resin (Tosoh Bioscience) pre-charged with Ni^2+^ ions and equilibrated in Lysis Buffer. The mixture was incubated for 3 h at 4°C on a rotating wheel. After extensive washing with Washing Buffer (50 mM Na₃PO₄ pH 7.5, 500 mM NaCl, 5% glycerol, 0.1% Tween 20, 10 mM imidazole), bound protein was eluted with 25 mL of Ni-NTA Elution Buffer (composition: 50 mM Na₃PO₄ pH 7.5, 150 mM NaCl, 5% glycerol, 300 mM imidazole) containing 1 mM PMSF, 1 mM Benzamidine 30 μg/mL Leupeptin, 30 μg/mL Pepstatin, 30 μg/mL Chymostatin, 30 μg/mL Aprotinin, protease inhibitor cocktail (EDTA-free c0mplete™, Roche). The eluted sample was combined with 5 ml of anti-FLAG M2 affinity resin (Sigma) equilibrated in Flag Buffer (50 mM Na₃PO₄ pH 7.5, 100 mM NaCl, 5% glycerol, 50 mM imidazole). The sample was incubated for 3 h at 4°C on a rotating wheel. Then, beads were collected by centrifugation, extensively washed with Flag Buffer. For fluorescent labelling, Halo-ligand (TMR (tetramethylrhodamine) (Promega, #G8252) at a concentration of 625 nM for labelling of cohesin and Alexa Fluor 488 at a concentration of 312.5 nM for labelling of NIPBL-MAU2) was added directly to the bead suspension to final volume of 8 mL. The mixture was incubated for 15 min at room temperature (RT), in the dark on a rotating wheel. The FLAG resin was collected by centrifugation, extensively washed with Flag Buffer. Bound protein was eluted with 25 ml Flag Elution Buffer (FLAG Buffer containing 3×FLAG peptide at 0.25 mg/mL) containing 1 mM PMSF, 1 mM Benzamidine 30 μg/mL Leupeptin, 30 μg/mL Pepstatin, 30 μg/mL Chymostatin, 30 μg/mL Aprotinin, protease inhibitor cocktail (EDTA-free c0mplete™, Roche). The sample was concentrated using a 30-kDa MWCO ultrafiltration system (Sartorius) at 4°C, until the volume was reduced to 0.5 mL. 20 mL aliquots of the sample were snap-frozen before storage at – 80°C.

### Nuclear extraction

For extraction of nuclear proteins, we used an adjusted version of NextPBM (22) protocol. Briefly, 2 confluent 10-cm^2^ Petri dishes with HeLa cells after lipofection, or cells endogenously expressing tagged protein were treated with 5 ml of culture media supplemented with 500 nM Janelia Fluor HALO ligand (Promega) for 1 h. This concentration was 5 times higher than concentrations used for Janelia Fluor ligands in SMADNE study, to ensure high levels of labelling (12). Then, cells were harvested, washed once with PBS, and pelleted. Pellet was resuspended in 1 mL Buffer A (10 mM HEPES pH 8,1.5 mM MgCl_2_, 10 mM KCl, 1x PIC (EDTA-free c0mplete™, Roche)) and incubated on ice for 10 min. Then, 50 μL of NP40 (Sigma) was added, cells were vortexed for 30 s at 800 rpm and isolated nuclei were spun down at 750 *g* for 5 min. Supernatant was removed and saved as cytoplasmic fraction. Then nuclei were resuspended in 300 μL of Buffer B (20 mM HEPES pH 8, 25% glycerol, 1.5 mM MgCl_2_, 420 mM NaCl, 1xPIC [EDTA-free c0mplete™, Roche]), to under high salt conditions extract the soluble fraction. Samples were left to incubate on ice for 1 h, with 10 s 800 rpm vortex step every 10 min. Samples were later centrifuged at 21000 *g* for 25 min at 4°C to separate nuclear extract (supernatant) from nuclei debris and chromatin (pellet). Nuclear extract stock was aliquoted, snap-frozen with LN_2_ and kept at –80°C. To estimate the concentration of tagged protein in nuclear extracts, serial dilutions of PD protein sample were run alongside NE sample on SDS-PAGE gel, followed by Western blotting. Signal intensities of the PD protein bands were used to generate a standard curve, from which the concentration of the target protein in the NE samples was estimated (Supplementary Figure 1C). For estimating cohesin NE concentration, RAD21 band intensity was used as a representative marker for the whole complex during WB image analysis.

### Protein pull-down

Proteins were pulled down from HeLa cells following an optimized protocol described previously by Iain F. Davidson et al. (23). For transiently overexpressing cells, two 10 cm^2^ plates of HeLa cells expressing the protein of interest were used. For pull-down of endogenously tagged proteins, a 1 mL pellet of HeLa cells (2.5 × 10⁸ cells) was processed. Buffer volumes, for nuclear extraction and pull-down of endogenous proteins, were scaled <u>up</u> according to cell number.

Briefly, nuclear extracts were prepared as described above, skipping the labelling step. To 200 µL of nuclear extract, 120 µL of anti-FLAG M2 affinity resin (Sigma, #A2220) equilibrated in 600 µL Buffer 1 (20 mM HEPES pH 7.5, 1.5 mM MgCl_2_, 10 mM KCl, 1 mM DTT, 420 mM NaCl, Tween 0.1%, 0.05% NP40, 1xPIC [EDTA-free c0mplete™, Roche]) was added. Samples were incubated for 2 h at 4°C with gentle rotation. Beads with protein were collected by centrifugation at 750 *g* for 5 min and washed 3 times with 500 µL of Buffer 2 (20 mM Tris pH 7.4, 500 mM NaCl, 5% glycerol, 1 mM DTT, 0.05% NP40, 1x PIC [EDTA-free c0mplete™, Roche]), followed by 3 additional washes with 500 µL of Buffer 3 (20 mM Tris pH 7.4, 150 mM NaCl, 5% glycerol, 0.05% NP40, 1x PIC [EDTA-free c0mplete™, Roche], 1 mM DTT). After each wash, beads were pelleted by centrifugation at 750 *g* for 5 min.

Bound proteins were eluted by incubating beads in 500 µL of Buffer 3 supplemented with 0.5 mg/mL 3×FLAG peptide (GenScript, #RP21087-10) for 30 min at 4 °C with rotation. Eluted material was concentrated to 100-200 µL using Vivaspin 500 centrifugal columns (100 kDa MWCO; Sartorius) according to the manufacturer’s instructions.

For CTCF-HALO-FLAG pull-down 0.15 mM ZnCl_2_ was added to all nuclear extraction and pull-down buffers, except for the elution step.

Concentrations of PD protein was calculated from BSA standard curve obtained from running serial dilutions of BSA on SDS-PAGE gel together with PD protein, followed by silver staining (Supplementary Figure 1C).

Chromatin concentration in NE and PD samples was measured using QuantiFluor® ONE dsDNA System (Promega, #E4871) kit in combination with DS-11 (DeNovix) fluorometer. dsDNA concentration in stock NE samples was ∼4.3 ng/µL. In PD stock samples it was ∼0.01 ng/µL.

### Labelling of pull-down proteins

For fluorescent labelling, Janelia Fluor (JF) HALO ligand (Promega) was added during the second wash with Buffer 3 to a final concentration of 2 µM. Samples were incubated for 30 min at room temperature with rotation, followed by a final 2 washes with Buffer 3 before elution. JF646 (Promega, #HT1060) was used for cohesin and JF503 (Promega, #HT1010) for CTCF.

To establish correct labelling conditions and ligand concentration, we have performed a test labelling experiment with different amounts of Janelia Fluor HALO ligand – JF549 (Promega, #HT1020) that were added to the beads during labelling step. Proteins were then run on an SDS-PAGE gel and fluorescent signal was compared to signal strength of a protein band after silver stain. No increase in fluorescence signal intensity was detected from the pulled-down proteins with higher ligand concentrations, which suggests that we are labelling at over-saturating conditions and we are achieving high labelling efficiency in tested conditions (Supplementary Figure 1A).

JF549 was used as a test ligand to the conditions to achieve near-saturating HaloTag® labelling. Although 500 nM JF549 already produced a fluorescence signal consistent with saturating labelling, a concentration of 2 µM was selected for subsequent experiments with JF503 and JF646 as a conservative measure to achieve high labelling efficiency across the different ligands.

### Western blotting

Cells were harvested by trypsinization and washed with PBS. Pellets containing approximately one million cells were lysed in Laemmli buffer (100 mM Tris-HCl pH 6.8; 200 µM DTT; 3% SDS; 20% glycerol; 0.05% bromophenol blue) and boiled at 97°C for 10 min. To shear genomic DNA, lysates were passed through a 29-gauge needle. Protein samples were resolved by SDS-PAGE and transferred to nitrocellulose membranes. Membranes were blocked for 1 h in 5% skimmed milk prepared in PBS-T. Then the membranes were incubated with primary antibodies diluted in 5% skimmed milk for 2 h at room temperature, followed by incubation with HRP-conjugated secondary antibodies for 1 h at room temperature. Chemiluminescent signals were detected using an iBright™ imaging system (ThermoFisher Scientific) and SuperSignal™ West Atto Ultimate Sensitivity Substrate (ThermoFisher Scientific, #A38554).

### Single molecule imaging

*Imaging of protein binding to DNA*. Single-molecule experiments were performed using a C-Trap Dymo 300 system (LUMICKS). Before experiments, the flow cell was prepared by blocking the protein channels with 2% BSA in PBS. All channels were then equilibrated with imaging buffer (50 mM Tris pH 7.5, 25 mM NaCl, 1 mM MgCl₂, 5% glycerol, 0.25 mg/mL BSA, 1 nM Trolox, 1 mM DTT, 0.21 U/ml PCD and 2.5 mM PCA), which was then used to dilute in and image the proteins (based on the dilution of the NE samples, NaCl concentration of imaging buffer was adjusted, so that final concentration of experimental samples would be 25 mM). Streptavidin coated polystyrene beads (4.34 µm; Spherotech) were introduced into channel 1 and caught in laser traps (21% trapping laser power). Beads were then transferred to channel 2, where a biotinylated DNA substrate was tethered between them. Force-extension profile of caught DNA was evaluated, to ensure that only single tethers were used in experiments. Protein samples diluted in imaging buffer, were flushed into channel 4 or 5 at 0.4 bar. Cohesin was diluted to 3 nM final concentration for PD sample and 5 nM for NE sample while CTCF was diluted to 1 nM for PD sample and 2 nM for NE, unless stated differently. These experimental protein concentrations were selected to achieve comparable numbers of observed binding events. After stopping the flow and incubating channel for 30 s, beads with DNA were moved to protein channel and kymographs were recorded at a constant tension of 10 pN and at 4% power of red laser and 3% power of blue laser.

*Force-extension analysis*. The optical-tweezer system and flow cell used for force-extension experiments were prepared as described above for kymograph acquisition. After moving the DNA tether caught between the beads to the protein channel, the beads were moved into proximity (4-5 µm) to relax the DNA substrate. Following a 1 min incubation, the beads were gradually moved apart to increase the force applied to the DNA up to approximately 60 pN. Data presented in the graphs were obtained from at least two independent experiments performed using two separate protein preparations.

To calculate the contour length (CL) the data was fitted to worm like chain (WLC) Marko-Siggia model according to the adjusted script provided by LUMICKS (https://github.com/lumicks/harbor). The CL of DNA incubated with protein sample was then subtracted from CL of naked DNA, resulting in ΔCL value. To obtain a better fit from data containing multiple “bridge breaking” events, only data points up to 10 pN were selected. In this way the final CL value should better represent size of whole DNA substrate, with its “bridged” regions (Supplementary Figure 2D, E).

*Imaging dark nuclear proteins*. To visualize unlabelled nuclear proteins, Sytox Orange was added to the imaging buffer at a final concentration of 5 nM. Tethered DNA was first incubated with the imaging buffer, NE or PD sample at 10 pN in channel 4, then transferred to channel 5 containing imaging buffer supplemented with the intercalating dye (43). Kymographs were acquired at 10 pN in channel 5 with the same green laser power (3%) and camera settings. Images of 60 s timeframe were exported using PyLake, and fluorescence signal intensity across the full DNA length, excluding the beads, was quantified over a 30 s window using Fiji software (23) and compared between samples. For each experimental replicate, images were exported using identical PyLake settings. Data obtained for each experimental replicate was normalized to measurements acquired under control conditions, in which DNA was incubated in the imaging buffer in the absence of protein. For the analysis, data from at least two separate experiments performed with two separate protein preparations was used, where 3 kymographs per experiment were selected.

*Bleaching of fluorophores*. Analysis of bleaching of fluorophores was performed according to the script available at GitHub (https://github.com/schaichm/Photostability-calculator) where lifetimes of both JF646 and JF503 exceed the calculated binding time (Supplementary Figure 1I). Briefly 5 nM NE Cohesin or 2 nM NE CTCF, where flushed into the protein channel in the flow cell, after 60 s incubation, kymographs of the surface were acquired, with acquisition parameters corresponding to the ones used in binding experiments. Then photon-count data extracted and analysed with the Photostability-calculator script.

*Data analysis*. Single-molecule data were exported using Bluelake software (LUMICKS) as .h5 files and subsequently processed and analysed using Lakeview (LUMICKS) and Pylake (LUMICKS). Pylake-based analyses were performed using custom Jupyter notebooks adapted from those available on the LUMICKS Harbor repository (https://github.com/lumicks/harbor).

Briefly, individual binding events were tracked using Lakeview, which was also used to determine the binding duration and diffusion coefficient of each track. Diffusion coefficients were calculated in Lakeview based on the covariance-based estimator (CVE) method (38, 39).

For the diffusion and binding time analysis of target proteins, data from at least two separate experiments performed with two separate protein preparations was used. For binding time analysis, regions of interest (ROIs) of approximately 240 s were selected from the recorded kymographs. Because some protein-binding events persisted until the end of the selected ROI, the analysis is biased toward underestimating the true binding times. For diffusion analysis, only tracks longer than 2 s were included, and tracks longer than 1 s were included for binding-duration analysis. For each kymograph, values from all tracks of correct length were averaged to obtain a single mean value per kymograph.

### Statistical analysis

GraphPad Prism was used for data visualization and statistical analysis. The number of biological and technical replicates is specified for each experimental method and in the corresponding figure legends. Statistical significance for cohesin and CTCF diffusion and binding-duration analyses was assessed using ordinary one-way ANOVA followed by Tukey’s multiple-comparisons test or a two-tailed Welch’s t-test, as appropriate. For Sytox Orange fluorescence measurements and force-extension experiments, statistical significance between conditions was assessed using ordinary one-way ANOVA followed by Tukey’s multiple-comparisons test. P-values ≤ 0.05 were considered statistically significant.

### Reagents

*Antibodies.* The following primary antibodies were used for Western blotting: anti-RAD21 (Cell Signaling, #12673T), anti-SMC3 (ThermoFisher Scientific, #A700-099), anti-SMC1 (Sigma, #PLA0017), anti-SA1 (Sigma, #HPA035015), anti-SA2 (Cell Signaling, #5882T), anti-β-tubulin (BioLegend, #605102), anti-H3 (Sigma-Aldrich, #06-755), and anti-CTCF (Cell Signaling, #3418S). Secondary antibodies used were anti-rabbit IgG (Cell Signaling, #7074P2) and anti-mouse IgG (ThermoFisher Scientific, #SA1-100).

## RESULTS

### Pull-down workflow produces proteins suitable for optical tweezer experiments and removes “dark” proteins

To isolate fluorescently labelled human proteins from their native state for optical-tweezer experiments while minimizing the disruptive effects of unlabelled proteins we developed pull-down from nuclear extract workflow (Figure 1A) (12, 22, 23). We used HeLa cells either transiently overexpressing tagged proteins or genetically engineered by CRISPR/Cas9 cell-line where tagged protein is expressed at endogenous levels. Protein levels were compared by Western blotting, where over-expression of CTCF-HALO-FLAG construct in HeLa cells resulted higher exogenous protein levels compared to wild-type CTCF. We also confirmed presence of tagged RAD21 in RAD21-HALO-FLAG HeLa cell line (the cell line was a gift from Dr. Jan-Michael Peters) (Supplementary Figure 1G). After the isolation of nuclei and the removal of the cytoplasmic fraction, nuclear extracts were prepared under high-salt conditions to selectively extract the soluble proteins from the nuclei, reducing carry-over of chromatin and associated components. The target protein was then isolated from the nuclear extract by pull-down using anti-FLAG agarose resin. SDS-PAGE, followed by Coomassie staining, was used to reveal the presence of unlabelled proteins in NE and PD protein samples. While multiple protein bands were observed in nuclear, cytoplasmic and chromatin fractions, the PD protein samples contained mostly bands corresponding to the expected molecular weights of the cohesin complex subunits and CTCF. Presence of target proteins was also confirmed by SDS-PAGE followed by silver staining and Western blot analysis (Figure 1B, C Supplementary Figure 1D-F, H). The same techniques were used to provide estimates of the target protein concentration in the NE and PD protein samples (Supplementary Figure 1C).

**Figure 1:**
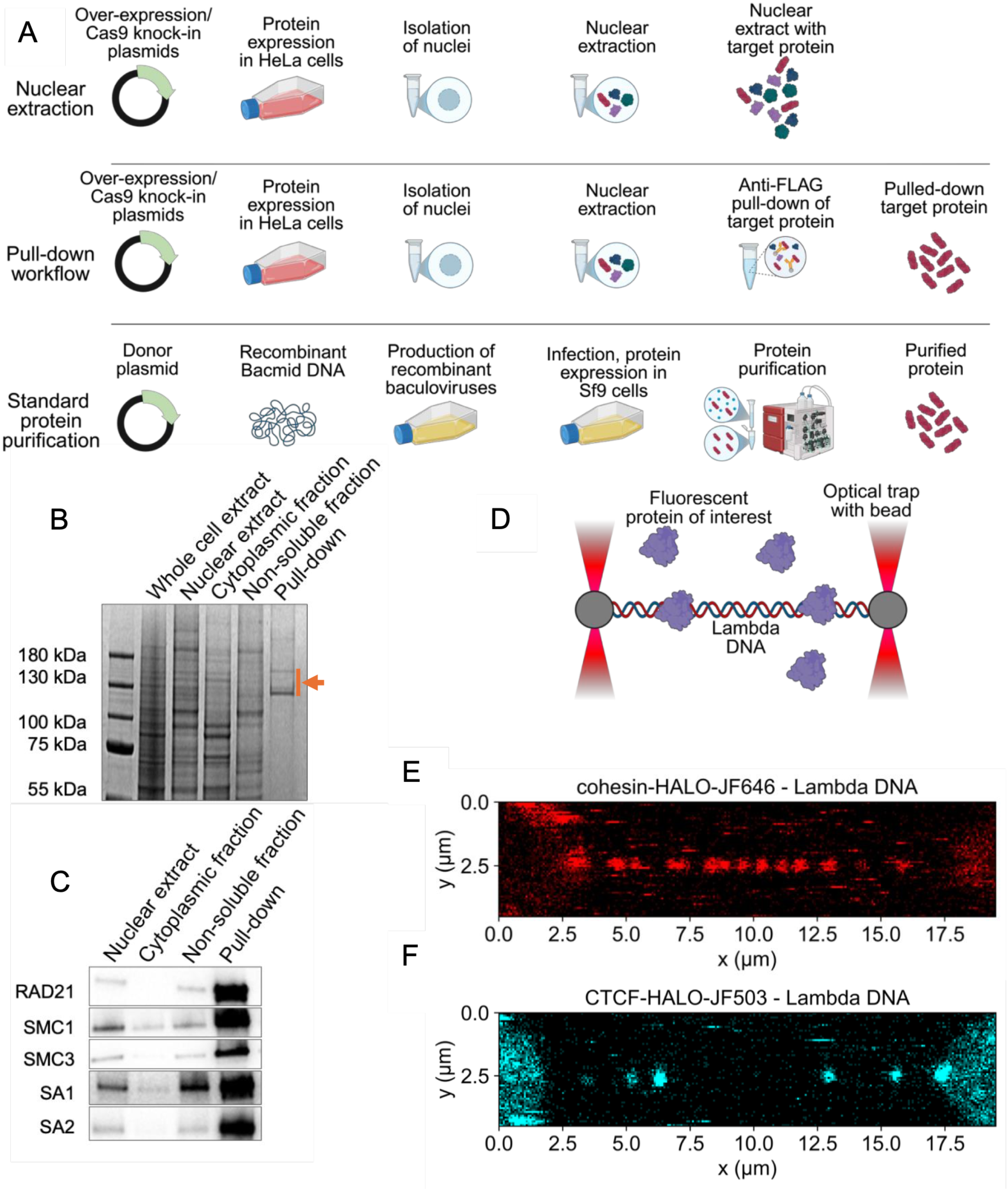
Cohesin and CTCF isolated from nuclear extracts by pull-down retain DNA-binding activity in C-Trap experiments. (**A**) Schematic overview of the workflows used to obtain proteins for single-molecule experiment; from top to bottom: nuclear extraction, pull-down workflow and standard protein purification (“Figure 1A” created in BioRender. Malinski, B. (https://BioRender.com/bisu6hj) is licensed under CC BY 4.0). (**B**) Silver-stained SDS-PAGE gel showing fractions obtained during nuclear extraction and pull-down from HeLa RAD21-HALO-FLAG cells. Lanes from left to right: protein ladder, whole-cell lysate, cytoplasmic fraction, nuclear extract, non-soluble fraction and pull-down sample. Protein bands expected to represent cohesin subunits highlighted by orange arrow. (**C**) Western-blot analysis of cohesin proteins: RAD21, SMC1, SMC3, STAG1, STAG2 in nuclear extract, cytoplasmic fraction, non-soluble fraction and pull-down protein sample from HeLa RAD21-HALO-FLAG cells. All pull-down input and fraction samples, apart from the PD fraction, were loaded at similar total protein amounts based on Bradford protein quantification. A higher amount of the PD fraction was loaded to improve detection sensitivity. (**D**) Cartoon showing how proteins bind to DNA in the optical tweezers system and how these binding events are represented in the corresponding 2D fluorescence scan (“Figure 1D” created in BioRender. Malinski, B. (https://BioRender.com/11ffetk) is licensed under CC BY 4.0). (**E**) 2D confocal scan of pulled-down cohesin-HALO-FLAG labelled with JF646 binding to a biotinylated λ-DNA substrate tethered between two streptavidin-coated beads trapped in the C-Trap system. (**F**) 2D confocal scan of pulled-down CTCF-HALO-FLAG labelled with JF503 binding to a biotinylated λ-DNA substrate tethered between two streptavidin-coated beads trapped in the C-Trap system.

Next, we examined the DNA-binding activity of PD proteins with the optical-tweezer instrument (C-Trap, LUMICKS). Following capture of streptavidin-coated beads, tethering of 48.5 kb dsDNA and incubation with our proteins (Figure 2A) we observed fluorescent foci along the DNA, corresponding to CTCF and cohesin from PD samples binding to DNA (Figure 1D-F). Together, these results show that our PD workflow produces fluorescent and functional proteins from HeLa cells that can be used in optical tweezer experiments, while simultaneously removing unlabelled nuclear proteins.

**Figure 2:**
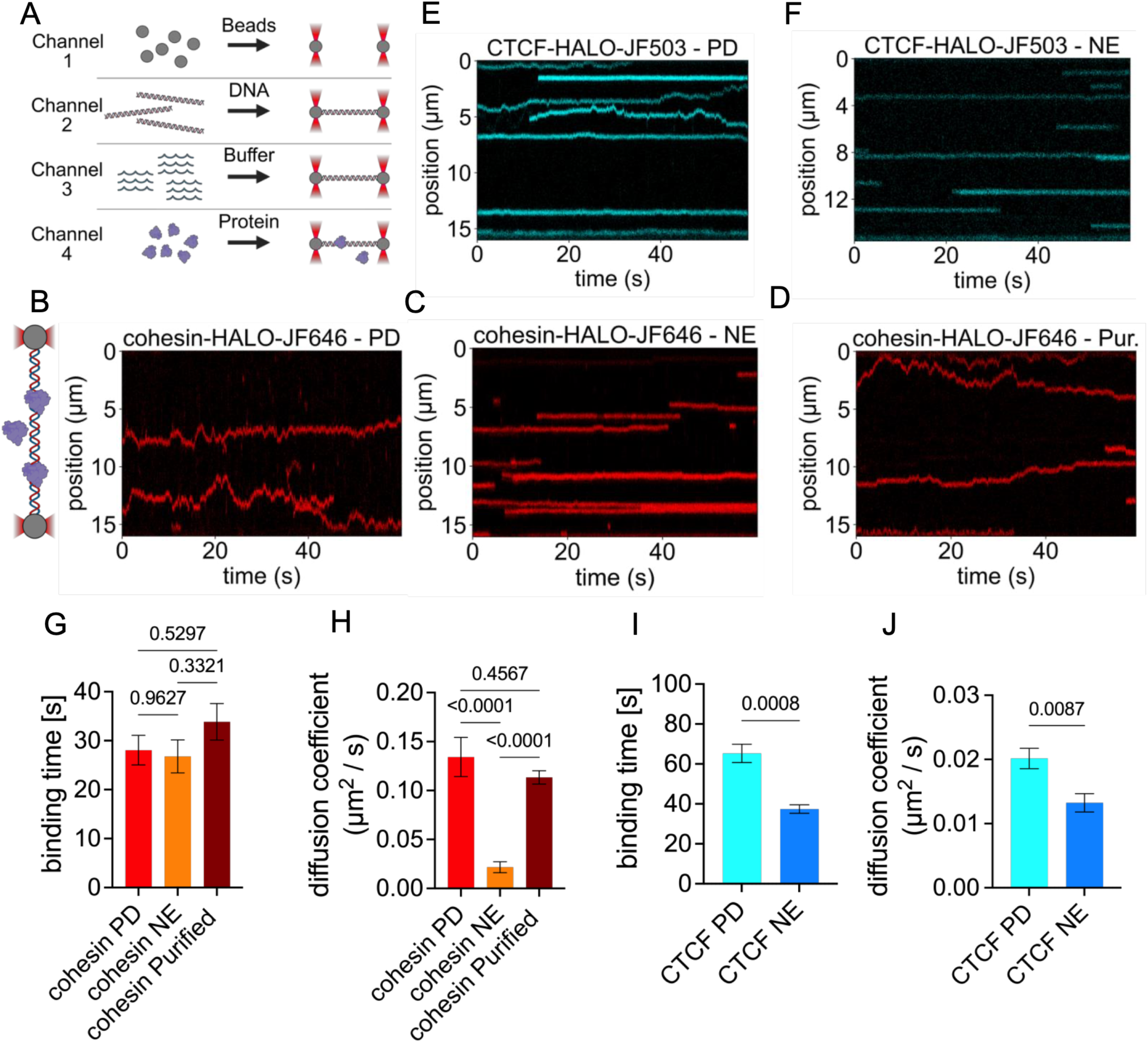
Method of protein preparation affects protein-DNA interactions. (**A**) Schematic overview of the experimental workflow in the multi-channel flow cell of the C-Trap system, showing capture of the beads, DNA tethering, and observation protein binding to the DNA substrate (“Figure 2A” created in BioRender. Malinski, B. (https://BioRender.com/8vk8j2f) is licensed under CC BY 4.0). (**B**) (Left) Cartoon of DNA substrate tethered between two streptavidin coated beads with fluorescent protein binding to it. To the right, representative kymograph showing binding to tethered DNA of PD cohesin-HALO-FLAG (“Figure 2B” created in BioRender. Malinski, B. (https://BioRender.com/17cc2vn) is licensed under CC BY 4.0). (**C**) Representative kymograph showing binding to tethered DNA of NE cohesin-HALO-FLAG. (**D**) Representative kymograph showing binding to tethered DNA of purified cohesin-HALO-FLAG. (**E**) Representative kymograph showing binding to tethered DNA of PD CTCF-HALO-FLAG. (**F**) Representative kymograph showing binding to tethered DNA of NE CTCF-HALO-FLAG. (**G**) Graph showing binding times to λ-DNA of cohesin-HALO-FLAG proteins obtained by pull-down workflow (28.05 ± 3.02 s; n_kymo_ = 6, n_track_ = 197), nuclear extraction (26.78 ± 3.38 s; n_kymo_ = 9, n_track_ = 196) and standard purification (33.85 ± 3.73 s; n_kymo_ = 6, n_track_ = 125). (**H**) Graph showing the average diffusion coefficients calculated from individual binding events of Cohesin-HALO-FLAG obtained from pull-down workflow (0.1342 ± 0.0200 µm^2^/s; n_kymo_ = 6, n_track_ = 149), nuclear extraction (0.0217 ± 0.0056 µm^2^/s; n_kymo_ = 9, n_track_ = 151), and standard protein purification (0.1134 ± 0.0069 µm^2^/s; n_kymo_ = 6, n_track_ = 108). (**I**) Graph showing binding times to λ-DNA of CTCF-HALO-FLAG proteins obtained by pull-down workflow (65.30 ± 4.56 s; n_kymo_ = 6, n_track_ = 94) and nuclear extraction (37.41 ± 2.15 s; n_kymo_ = 6, n_track_ = 160). (**J**) Graph showing the average diffusion coefficients calculated from individual binding events of CTCF-HALO-FLAG obtained from pull-down workflow (0.0202 ± 0.0016 µm^2^/s; n_kymo_ = 6, n_track_ = 88) and nuclear extraction (0.0132 ± 0.0014 µm^2^/s; n_kymo_ = 6, n_track_ = 151). For figures (G-J) “n_kymo_” represents the number of separate kymographs included in the analysis, and “n_track_” represents number of total binding events from all kymographs. Kymographs used for data analysis were collected from at least two independent experiments performed on different days using two independent protein preparations. The errors and error bars represent SEM of the data sets.

### Method of protein preparation affects protein-DNA binding dynamics

To determine if there are differences in protein behaviour during optical-tweezer experiments among different protein preparation methods, we compared proteins obtained with our PD, NE approach and proteins purified with a more standardized protein purification method which uses the baculovirus/insect cell system (3, 33, 40, 41). Specifically, we focused on the DNA-binding behaviour across these protein preparations. Purified cohesin was labelled with TMR as opposed to JF646 used for PD and NE cohesin. After tethering double stranded lambda DNA between beads and incubating it with protein samples diluted in imaging buffer, we recorded kymographs showing protein binding events over time (Figure 2A-F). First, we quantified the binding times of cohesin and CTCF on dsDNA across the preparation methods. Cohesin from all the preparations displayed similar binding time to DNA (Figure 2G). In contrast, PD CTCF showed approximately 2-fold longer binding time on DNA compared to NE protein (Figure 2I). We theorize that the observed difference in binding time between NE and PD CTCF may come from the presence of unlabelled nuclear co-factors present in the NE sample which can negatively influence the DNA-binding affinity of the fluorescent labelled protein of interest (9).

To see if “dark” proteins can affect protein diffusive behaviour, we calculated diffusion coefficient of target proteins bound to DNA (38, 39). Purified and PD cohesin showed diffusive behaviour on DNA. Cohesin from NE did not show such behaviour, instead it remained largely stationary after binding to DNA (Figure 2B-D, H). A similar difference was observed for PD and NE CTCF, where the pulled-down protein was more mobile on the DNA strand, compared to the NE CTCF, which stayed in its initial binding spot (Figure 2E, F, J). We speculate that the non-diffusive behaviour of NE target proteins might be caused by presence of unlabelled proteins which bind to the optically trapped DNA, creating physical blocks, or directly associate with our proteins of interest affecting their behaviour.

### Unlabelled proteins from NE bind to DNA substrate, influencing cohesin and CTCF DNA binding dynamics

To confirm the impact of nuclear proteins on cohesin DNA-binding properties, we added NE WT sample, at same concentration of the NE cohesin experiments, to PD cohesin before recording the kymographs. In this conditions, the diffusive behaviour of PD cohesin was abolished and the diffusion values closely resembled those observed for NE cohesin (Figure 3G), confirming that the presence of NE sample components is responsible for the observed reduction in diffusion coefficient of fluorescent proteins.

**Figure 3:**
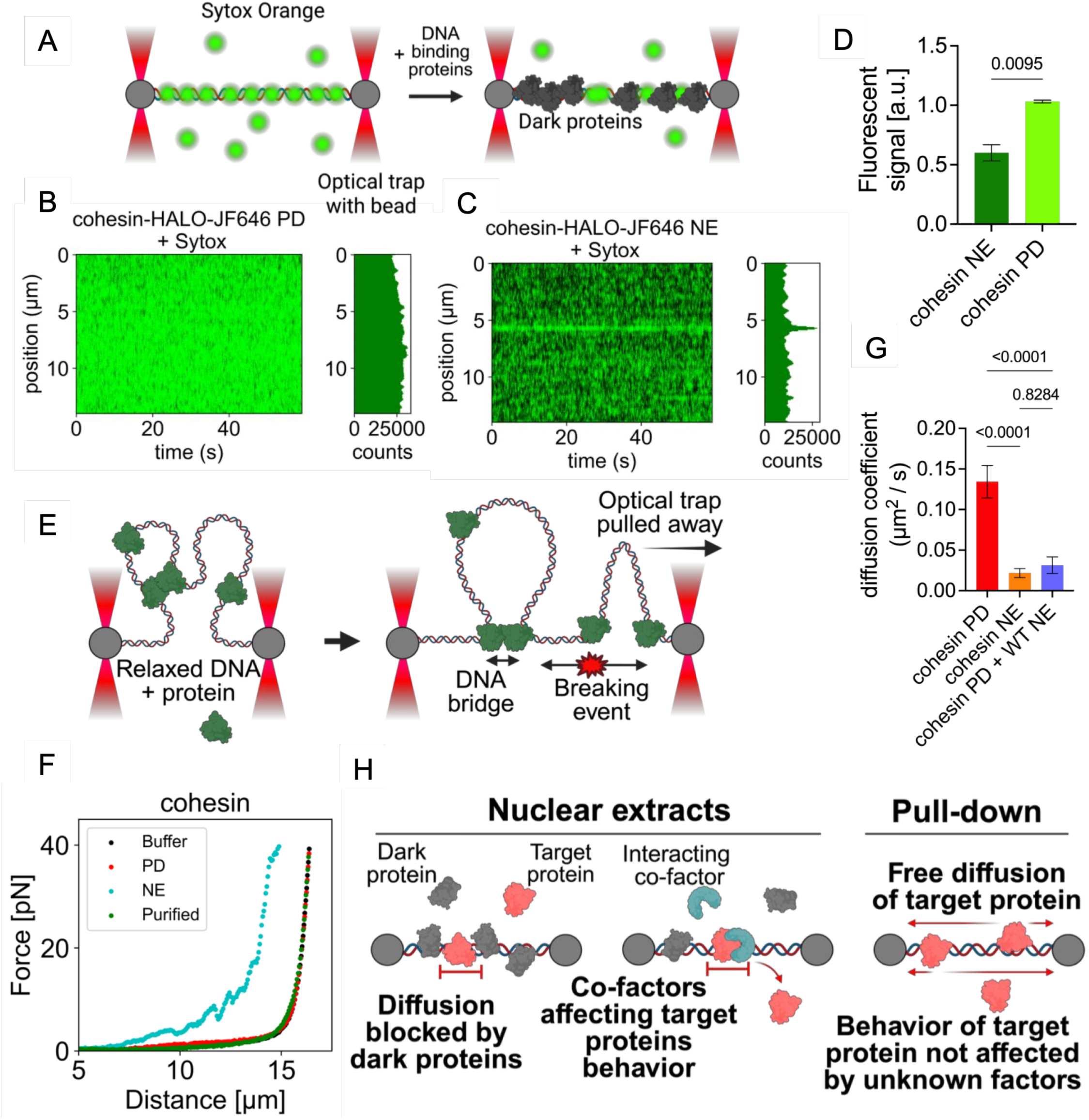
Unlabelled proteins from NE bind to DNA substrate, influencing cohesin and CTCF DNA binding dynamics. (**A**) Cartoon showing the Sytox Orange intercalating abilities with and without the presence of DNA binding proteins (“Figure 3A” created in BioRender. Malinski, B. (https://BioRender.com/mpxf0gf) is licensed under CC BY 4.0). (**B**) Representative kymograph (left) showing Sytox Orange binding to λ-DNA pre-incubated with pull-down cohesin-HALO-FLAG, and the corresponding histogram (right) showing the photon count distribution along the DNA. (**C**) Representative kymograph (left) showing Sytox Orange binding to λ-DNA pre-incubated with nuclear-extract of cohesin-HALO-FLAG, and the corresponding histogram (right) showing the photon count distribution along the DNA. (**D**) Graph showing comparison in fluorescent signal [a.u.] of Sytox Orange bound to DNA that was before preincubated with cohesin-HALO-FLAG obtained with nuclear extracts (0.600 ± 0.0682 a.u.) and our PD workflow (1.032 ± 0.115 a.u.), normalized to imaging buffer control. The errors and error bars represent SEM of the data sets. (**E**) Cartoon illustrating the force-extension experimental setup, in which force is applied to the DNA by moving one bead away from the other to disrupt protein-mediated DNA bridges (“Figure 3E” created in BioRender. Malinski, B. (https://BioRender.com/8ufjpl9) is licensed under CC BY 4.0). (**F**) Representative force-extension curves for the tethered λ-DNA substrate that was incubated with imaging buffer (black), cohesin-HALO-FLAG obtained with pull-down (red), nuclear extraction (blue) or standard purification (green). (**G**) Graph showing the average diffusion coefficients (µm^2^/s) calculated from individual binding events of cohesin-HALO-FLAG obtained from pull-down workflow (0.1342 ± 0.0200 µm^2^/s; n_kymo_ = 6, n_track_ = 149), nuclear extraction (0.0217 ± 0.0056 µm^2^/s; n_kymo_ = 9, n_track_ = 151), and experimental set-up where nuclear-extract was added to pull-down target protein (0.0313 ± 0.0102 µm^2^/s; n_kymo_ = 6, n_track_ = 76). “n_kymo_” represents the number of separate kymographs included in the analysis, and “n_track_” represents number of total binding events from all kymographs. Kymographs were collected from at least two independent experiments performed on different days using two independent protein preparations. The errors and error bars represent SEM of the data sets. (**H**) Cartoon showing possible effects of dark proteins present in nuclear extracts on DNA-binding behaviour of fluorescent target protein (“Figure 3H” created in BioRender. Malinski, B. (https://BioRender.com/akqiy8i) is licensed under CC BY 4.0).

To see if unlabelled nuclear proteins bind to DNA and if they can also affect the force data acquired with optical tweezers, we generated force extension curves by manipulating the positions of beads with tethered DNA in the optical tweezers system (6, 32). In experiments where DNA was incubated with NE cohesin samples, we observed drops in force, which we speculate that correspond to breaks in protein mediated DNA bridges or loops (Figure 3E).

On the other hand, in experiments with PD and purified cohesin, we did not observe such events, and the force-distance curve resembled the one of DNA incubated with only imaging buffer (Figure 3F). Similar differences were observed for PD and NE CTCF as well (Supplementary Figure 2F).

To quantify these differences, we fitted the force extension curve data to the worm-like chain (WLC) model to determine the contour lengths (CL) of the DNA substrate after incubation with proteins. We then calculated the change in CL (ΔCL) relative to DNA incubated with imaging buffer. For both NE cohesin and NE CTCF, DNA incubated with these samples showed higher ΔCL than DNA incubated with PD proteins, whose ΔCL remained similar to that of naked DNA (Supplementary Figure 2D, E). This suggests that additional DNA-bridging interactions occur in NE samples, resulting in an apparent shortening of the DNA CL due to protein-mediated DNA compaction.

Purified CTCF has been previously reported to establish DNA bridges in a similar experimental setting, but we did not observe such events with our PD sample at 1nM protein concentration (32). These observations suggest that NE samples contain additional DNA-binding “dark” proteins that form force-sensitive interactions, so impacting data read-out from optical tweezers experiments. Such interactions can either depend on the presence of biologically relevant cofactors that are lost during pull-down or purification, or they can arise from non-specific background material. As a result, it becomes difficult to distinguish between functionally relevant interactions and experimental artifacts when using nuclear extracts.

To finally visualize the presence of unlabelled nuclear proteins on the DNA, we imaged lambda DNA in the presence of the intercalator dye Sytox Orange (Figure 3A). Proteins bound to DNA should limit intercalating ability of the dye therefore lowering fluorescent signal (43). We observe that DNA incubated with PD proteins exhibited a homogeneous fluorescence signal along its full length. Interestingly, DNA pre-incubated with NE displayed heterogenous signal with darker and brighter regions (Figure 3B, C, Supplementary Figure 2A, B). We speculate that darker spots correspond to regions bound by proteins such that the dye cannot intercalate, while brighter spots can correspond to protein aggregates containing carry-over chromatin, which gets labelled creating bright foci. The overall strength of fluoresce signal was reduced by around 50% in NE cohesin and 25% in CTCF NE as compared to DNA pre-incubated in just imaging buffer (Figure 3D, Supplementary Figure 2C). In addition, no difference in signal strength was observed after incubation of the DNA with PD proteins (Figure 3D, Supplementary Figure 2C).

Together these results show that nuclear proteins present in the NE bind to DNA substrate used in optical-tweezers experiments, influencing the DNA-binding kinetics of fluorescently labelled protein blocking its diffusive behaviour and/or affecting its binding time to DNA. This effect can be caused by unlabelled protein binding to DNA or by regulatory mechanisms based on direct “dark” protein binding to the protein of interest. Notably, these effects are observed in nuclear extracts from either cells transiently transfected for over-expressing the protein of interest or CRISPR/Cas9 lines modified to produce a fluorescent tagged version of the protein of interest at endogenous level. Despite higher abundance of fluorescent labelled protein in NE samples obtained from overexpressing cells, which then requires greater dilution of experimental samples and therefore reduces the concentration of nuclear material, these lower amounts of “dark” proteins can still affect the behaviour of the target protein. This should be considered when interpreting single-molecule data obtained with NE based approaches.

## DISCUSSION

Single-molecule methods like optical tweezers provide great insight into the mechanisms of protein-DNA interactions (1–5). However, these approaches typically require purified proteins which can take from weeks up to months to obtain (17). The need for easier and faster methods to get functional and fluorescent labelled proteins can be solved using NE in combination with optical tweezers (12, 13, 19). Here, we show that, while NE can serve as a useful starting point to study the binding profile of a target fluorescent protein using optical tweezers, the presence of “dark” proteins can influence results in ways that are not necessarily reflective of native behaviours. As these components cannot be directly observed or quantified, their contribution to the measured behaviour remains difficult to assess (12, 13, 19). As a solution we present an optimized PD method for isolating fluorescent native proteins from mammalian cells, which eliminates impact of “dark” proteins from NE protein samples. One reason why pull-down-based protein preparation strategies have not been widely adopted in optical-tweezers experiments is that the field has traditionally been dominated by biochemical and biophysical studies using highly purified recombinant systems. In contrast, pull-down and immunoprecipitation approaches are more commonly used in cell and molecular biology, and their integration with single-molecule platforms such as the C-Trap is relatively recent. In addition, pull-down preparations can contain non-specifically co-purified proteins, residual elution peptides, or other sample components that may complicate the interpretation of sensitive single-molecule and force measurements. These effects are expected to be even more pronounced when working directly with nuclear extracts. (24).

Our workflow substantially reduces the presence of unlabelled nuclear material, as shown by the absence of non-specific bands in PD samples on silver-stained SDS-PAGE gels compared to NE (Figure 1B, Supplementary Figure 1D, E). As a result, this approach provides a controlled intermediate approach between NE and standard purified systems, where the target protein retains its endogenous subunit composition and post-translational modifications while removing background contributions from non-specific components, therefore improving the interpretation of single-molecule measurements; in fact, we present direct evidence of “dark” proteins effect on single-molecule data output.

Most NE approaches for optical tweezers experiments use plasmid transient transfection as a strategy for expressing the fluorescent labelled protein of interest (12, 13, 44). We propose that the ability to isolate target proteins from either over-expressing transiently transfected cells or engineered lines producing the target protein at endogenous levels broadens the applicability of our method, because it eliminates the need to design and construct overexpression plasmids, as well as to optimize expression levels to minimize the influence of nuclear proteins. On top of it, it has been previously shown that protein over-expression can disrupt the cellular environment and protein homeostasis, which can further affect the behaviour of the target protein in single-molecule experiments while using NE samples (45–47). When combined with stable expression, our PD approach preserves protein complexes, as observed here for the cohesin core complex without the need for co-expressing individual subunits, as typically required in standard purification methods. Furthermore, when studying multi-protein complexes, all components would need to be over-expressed to preserve the correct stoichiometry, which can be technically challenging (12, 48). With the lowered technical barriers for single-molecule studies, we believe that the PD approach might make it easier to uncover new more complex aspects of protein-protein and protein-DNA interactions.

Nevertheless, the NE method remains a suitable rapid approach to investigate protein-DNA interactions using optical tweezers. It has been successfully applied to study protein-DNA interactions of DNA repair proteins and DNA ligase 3α. Interestingly, proteins such as 8-oxoguanine DNA glycosylase 1 (OGG1), DNA Ligase 3α (LIG3α), Poly(ADP-ribose) polymerase 1 (PARP1) and UV-damaged DNA-binding 2 (UV-DDB2) investigated using NE-based optical tweezers assays have been reported to display mostly non-diffusive behaviour on DNA, whereas replication protein A complex (RPA) and thymine-DNA glycosylase (TDG) represent notable exceptions (12, 13, 44, 49). While these observations prove that diffusive protein movement can be detected in NE, our findings, where cohesin and CTCF are largely immobile in the presence of NE but diffuse in PD and purified samples suggest that interactions with “dark” nuclear proteins may alter the apparent DNA-binding dynamics of some target proteins. Consequently, the absence of diffusion in NE-based experiments may not always reflect the intrinsic behaviour of the investigated protein. The effect of NE was also studied by adding extract to purified OGG1 protein, where binding specificity and binding time of target protein varied between conditions with and without NE (13). We propose that a more comprehensive understanding of protein-DNA interactions can be achieved by integrating data from both NE and PD based experiments to establish final conclusions about protein behaviour.

In the more complex force-extension experimental setup, the force drops observed mostly in NE samples likely arise from interactions involving “dark” proteins, as such events were significantly less frequent or absent in experiments carried out with PD and purified protein batches. These findings highlight that measurements performed with NE samples may reflect both the protein of interest and additional unlabelled factors, making mechanistic interpretation more challenging and therefore proving PD proteins to be more suitable for such analysis.

Using both NE and PD proteins generated through the same workflow reduces several variables that are otherwise introduced when comparing nuclear extracts with independently purified recombinant proteins. Because NE and PD samples can originate from the same biological material, they share the same protein tags, labelling strategy and post-translational modification background. Combining measurements from both conditions enables a more direct comparison of protein behaviour while minimizing variables arising from recombinant expression, purification and labelling procedures.

In summary, our proposed PD workflow provides a rapid method for obtaining fluorescently labelled human protein complexes suitable for single-molecule optical tweezers fluorescence microscopy. By bridging the gap between nuclear extracts and highly purified protein systems, approach provides a powerful complementary tool that can be integrated with both strategies and used independently to dissect protein behaviour under more controlled biochemical conditions.

## ACKNOWLEDGEMENTS

We thank Dr. Jan-Michael Peters and members of his research group (IMP, Vienna, Austria) for generously providing the HeLa RAD21-HALO-FLAG cell line.

Graphical abstract was prepared with the use of BioRender (Malinski, B. (2027). GRAPHICAL ABSTRACT. Created in BioRender. https://BioRender.com/0o17zfv).

## AUTHOR CONTRIBUTIONS

**Bartosz Maliński**: Conceptualization, Data Curation, Formal Analysis, Investigation, Methodology, Visualization, Software, Resources, Writing – original draft, Writing – review & editing. **Colleen C. Caldwell**: Conceptualization, Resources, Supervision, Writing – review & editing. **Polina Selkova**: Resources. **Giuseppe Cortone**: Resources. **Francesca M. Pisani**: Resources, Writing – review & editing. **Marco Simonetta**: Conceptualization, Investigation, Funding Acquisition, Project Administration, Supervision, Writing – review & editing. **Gijs J. L. Wuite**: Conceptualization, Funding Acquisition, Project Administration, Supervision, Writing – review & editing.

## SUPPLEMENTARY DATA

Supplementary Data are available at NAR online.

## CONFLICT OF INTEREST

G.J.L.W. serves on the technical advisory board and holds shares in LUMICKS B.V. B.M. was employed through CohesiNet PhD MSCA network at LUMICKS B.V. as a PhD candidate during the period in which this work was conducted. M.S. was employed by LUMICKS B.V. during the period in which this work was conducted, holds stock options in LUMICKS B.V., and is the founder of SMeasyBio LLC, which develops consumables for optical tweezers experiments. LUMICKS B.V. develops and commercializes optical tweezers and single-molecule instrument – C-Trap, used in this study. The other authors declare no competing interests.

## FUNDING

This work was supported by the: Research funded by HORIZON EUROPE Marie Sklodowska-Curie Action Doctoral Network CohesiNet (Grant Agreement n.101072505), Dutch Research Council (OCENW.GROOT.2019.012), European Research Council (883240).

## DATA AVAILABILITY

The datasets generated and/or analysed during the current study are publicly available in the Zenodo repository: https://doi.org/10.5281/zenodo.23187070.

