## Supplementary Figures for "Protein pull-down from nuclear extracts yields functional cohesin and CTCF for single-molecule experiments"

### SUPPLEMENTARY DATA

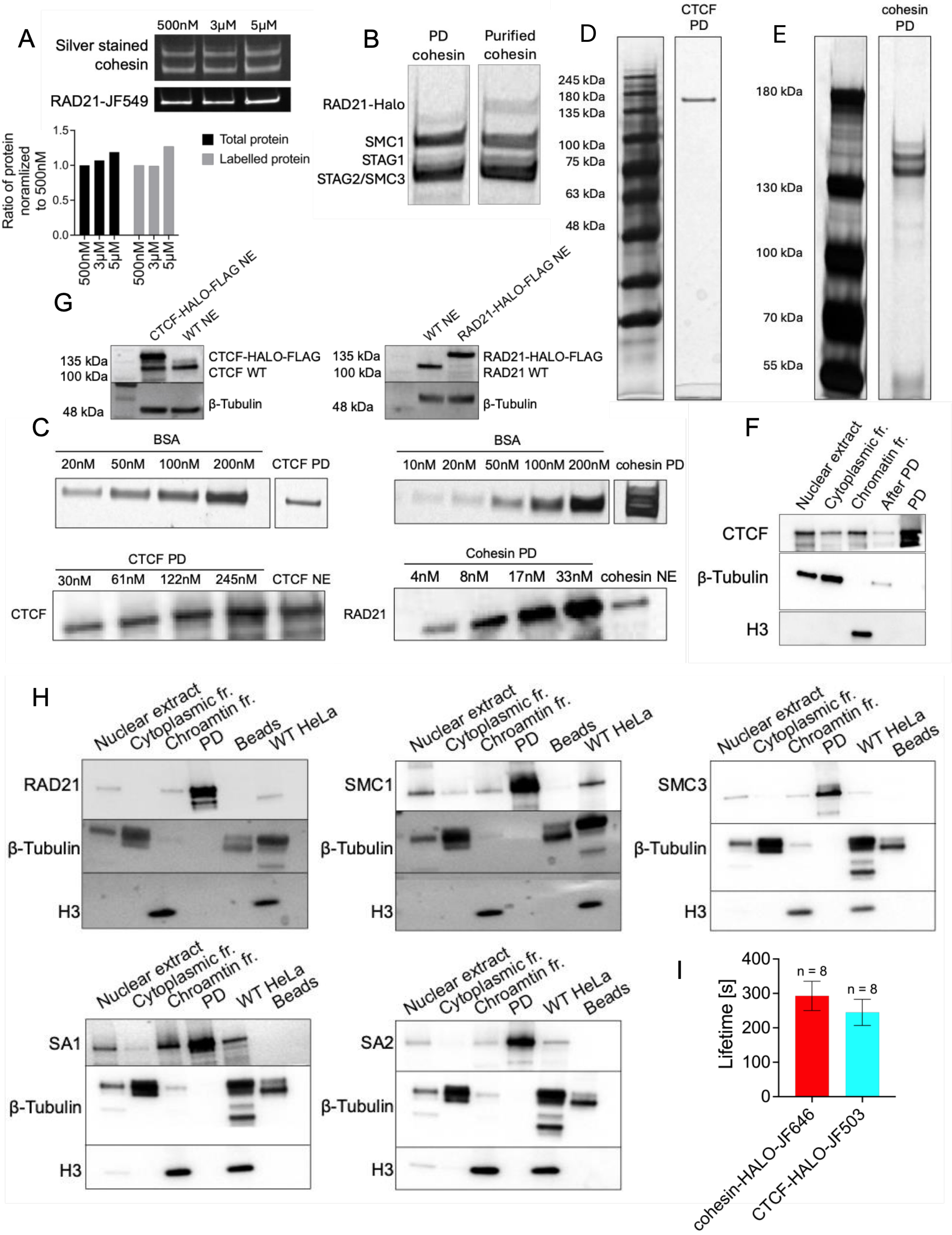

A
500nM
3μM
5μM
Silver stained cohesin
RAD21-JF549
Ratio of protein noramlized to 500nM
1.5
1.0
0.5
0.0
Total protein
Labelled protein
500nM
3μM
5μM
500nM
3μM
5μM
B
PD cohesin
Purified cohesin
RAD21-Halo
SMC1
STAG1
STAG2/SMC3
D
CTCF PD
245 kDa
180 kDa
135 kDa
100 kDa
75 kDa
63 kDa
48 kDa
E
cohesin PD
180 kDa
130 kDa
100 kDa
70 kDa
55 kDa
G
CTCF-HALO-FLAG NE
WT NE
135 kDa
100 kDa
48 kDa
CTCF-HALO-FLAG
CTCF WT
β-Tubulin
WT NE
RAD21-HALO-FLAG NE
135 kDa
100 kDa
48 kDa
RAD21-HALO-FLAG
RAD21 WT
β-Tubulin
C
BSA
20nM
50nM
100nM
200nM
CTCF PD
BSA
10nM
20nM
50nM
100nM
200nM
cohesin PD
CTCF PD
30nM
61nM
122nM
245nM
CTCF NE
CTCF
Cohesin PD
4nM
8nM
17nM
33nM
cohesin NE
RAD21
F
Nuclear extract
Cytoplasmic fr.
Chromatin fr.
After PD
PD
CTCF
β-Tubulin
H3
H
Nuclear extract
Cytoplasmic fr.
Chroamtin fr.
PD
Beads
WT HeLa
RAD21
β-Tubulin
H3
Nuclear extract
Cytoplasmic fr.
Chroamtin fr.
PD
Beads
WT HeLa
SMC1
β-Tubulin
H3
Nuclear extract
Cytoplasmic fr.
Chroamtin fr.
PD
WT HeLa
Beads
SMC3
β-Tubulin
H3
Nuclear extract
Cytoplasmic fr.
Chroamtin fr.
PD
WT HeLa
Beads
SA1
β-Tubulin
H3
Nuclear extract
Cytoplasmic fr.
Chroamtin fr.
PD
WT HeLa
Beads
SA2
β-Tubulin
H3
I
Lifetime [s]
400
300
200
100
0
n = 8
n = 8
cohesin-HALO-JF646
CTCF-HALO-JF503

**Supplementary Figure 1**: Labelling efficiency and concentration analysis. (**A**) Pull-down cohesin-HALO-FLAG samples labelled with increasing final concentrations of JF549 (from left to right: 500 nM, 3 μM, and 5 μM) were used for SDS-PAGE then analysed by silver staining (top) and fluorescence imaging (bottom) to determine the saturating labelling concentration. (**B**) Pull-down (left) and purified (right) cohesin-HALO-FLAG analysed by SDS-PAGE followed by silver staining. (**C**) Top two panels show BSA standards (10, 20, 50, 100, and 200 nM) and pull-down Cohesin-HALO-FLAG samples, analysed by SDS-PAGE followed by silver staining to estimate pull-down protein concentration. Thirds panel from the top shows pull-down Cohesin-HALO-FLAG samples at 4, 8, 17, and 33 nM, together with nuclear extract samples that were analysed by SDS-PAGE and Western blotting to estimate target protein concentration. Bottom three panels show same concentration analysis performed for CTCF-HALO-FLAG pull-down and nuclear extract samples. (**D**) Pull-down CTCF-HALO-FLAG analysed by SDS-PAGE followed by silver stain. (**E**) Pull-down cohesin-HALO-FLAG analysed by SDS-PAGE followed by silver stain. (**F**) Nuclear extract, cytoplasmic fraction, chromatin fraction and pull-down protein sample from HeLa CTCF-HALO-FLAG cells, analysed by SDS-PAGE followed by Western blotting against CTCF, β-tubulin, and histone H3. (**G**) Samples of NE from HeLa CTCF-HALO-FLAG and WT cells (left) and HeLa WT and RAD21-HALO-FLAG cells analysed by SDS-PAGE followed by Western blotting against CTCF, RAD21 and β-Tubulin. (**H**) Obtained from HeLa RAD21-HALO-FLAG cells: nuclear extract, cytoplasmic fraction, chromatin fraction, PD, beads and HeLa WT whole cell lysate samples, analysed by SDS-PAGE followed by Western blotting against target cohesin complex protein (from left to right, top to bottom: RAD21, SMC1, SMC3, SA1 and SA2), β-Tubulin and histone H3. All pull-down input and fraction samples, except for the PD fraction, were loaded at similar total protein amounts based on Bradford protein quantification. A higher amount of the PD fraction was loaded to improve detection sensitivity and to assess the presence or absence of chromatin- and cytoplasmic-proteins. (**I**) Lifetime of fluorophores used in this study, JF646 used to label cohesin (292.7 ± 42.64 s) and JF503 used to label CTCF (244.8 ± 38.08 s), before they bleached. For analysis NE samples were used. The errors and error bars represent SEM of the data sets.

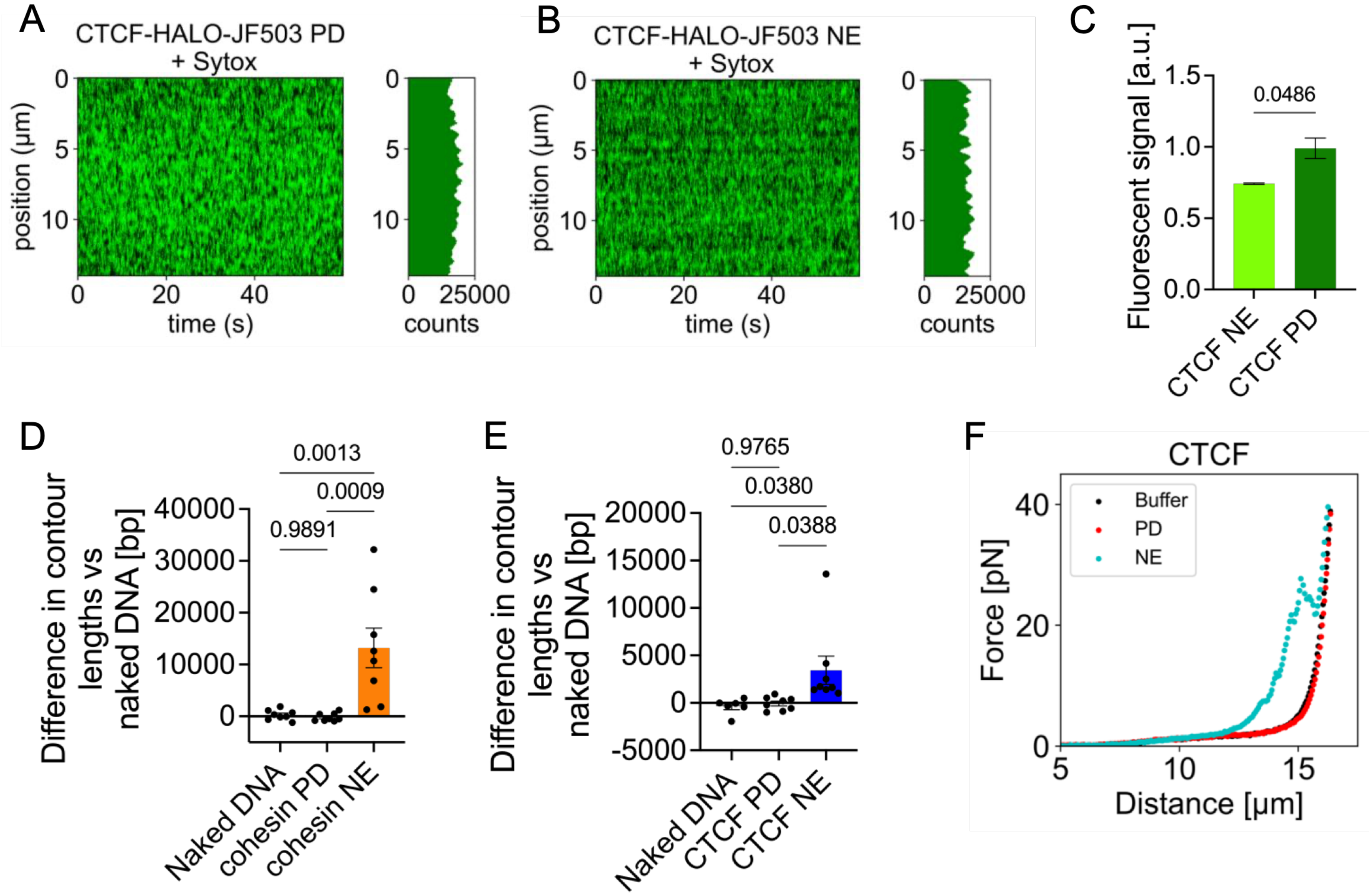



**Supplementary Figure 2**: Unlabelled proteins from NE bind to DNA substrate, influencing target protein behaviour. (**A**) Representative kymograph (left) showing Sytox Orange binding to λ-DNA pre-incubated with pull-down CTCF-HALO-FLAG, and the corresponding histogram (right) showing the photon count distribution along the DNA. (**B**) Representative kymograph (left) showing Sytox Orange binding to λ-DNA pre-incubated with nuclear extract of CTCF-HALO-FLAG, and the corresponding histogram (right) showing the photon count distribution along the DNA. (**C**) Graph showing comparison in fluorescent signal [a.u.] of Sytox Orange bound to DNA that was before preincubated with CTCF-HALO-FLAG obtained with nuclear extracts 0.7417 ± 0.0051 a.u.) and our pull-down workflow (0.9898 ± 0.0717 a.u.), normalized to imaging buffer control. (**D**) Graph showing the difference in DNA contour length following incubation with cohesin-HALO-FLAG (PD -184.9 ± 277.8 bp; NE 13210 ± 3808 bp) and (**E**) CTCF-HALO-FLAG (PD -76.88 ± 246.4 bp; NE 3429 ± 1491 bp) from different preparations, obtained by fitting force-extension data to the worm-like chain (WLC) model. (**F**) Representative force-extension curves for the tethered λ-DNA substrate that was incubated with imaging buffer (black), CTCF-HALO-FLAG obtained with pull-down (red) or nuclear extraction (blue).
